# A capacity-limited PKARIα buffer attenuates transient but not sustained β-adrenergic cAMP responses

**DOI:** 10.64898/2026.12.04.767568

**Authors:** Debasmita Banik, Paolo Annibale

## Abstract

Cyclic AMP signalling downstream of β-adrenergic receptors is shaped not only by its synthesis and degradation but by the high-affinity binding sites that hold most of the intracellular messenger at rest. The type Iα regulatory subunit of protein kinase A (PKARIα) is the dominant such site and additionally partitions into biomolecular condensates. However how the buffer abundance governs the cell-wide kinetics of a receptor-evoked cAMP response has not yet been resolved. Here we artificially altered cellular buffering strength by overexpressing full-length PKARIα in HEK293 cells and followed free cytosolic cAMP by confocal FRET biosensing with automated single-cell cytosolic segmentation, interpreting the measurements with a minimal kinetic model of buffered cAMP. Overexpression increased the number of cAMP-binding puncta reported by the fluorogenic analogue 8-FDA-cAMP but did not lower resting cytosolic cAMP. The response to a near-EC50 β-adrenergic stimulus was attenuated and delayed, with an approximately three-fold reduction in the early peak that decayed as the two conditions converged on a common steady state. Consistent with a capacity-limited buffer, attenuation scaled with expression level and a brief stimulus terminated by propranolol was abolished altogether in overexpressing cells. Dissolving condensates with 1,6-hexanediol abolished the difference between overexpressing and control cells, placing the spare buffering capacity in the phase-separated pool. PKARIα abundance therefore sets the temporal bandwidth of β-adrenergic cAMP signalling while preserving its steady-state set point, offering cells a means of tuning sensitivity to transient catecholamine exposure.

## Introduction

Cyclic AMP (cAMP) is an ubiquitous second messenger that transduces signals from Gs-coupled receptors, including the β-adrenergic receptors, into a wide range of cellular responses. A central theme of the last two decades is that cAMP does not act as a uniform intracellular pool but is instead organised into spatially and temporally distinct compartments, so that the same messenger can encode different outputs depending on where and when it rises (Yadav and Zaccolo 2025).

Genetically encoded Förster resonance energy transfer (FRET) biosensors have made measuring this process possible, reporting free cAMP with subcellular resolution as well as high temporal resolution. An early and influential application of FRET biosensing to monitoring cAMP levels in a cell combined a fluorescent cAMP sensor with quantitative modelling to dissect the kinetics of β2-adrenergic signalling in HEK293 cells, showing that isoproterenol elicits a transient cAMP pulse that peaks and then decays within a few minutes, shaped by receptor desensitisation and by protein kinase A (PKA)-driven stimulation of phosphodiesterase activity (Violin et al. 2008). Subsequent generations of EPAC-based sensors, such as EPAC S^H187^, further improved brightness, photostability and dynamic range, and are now widely used to follow cAMP in real time (Klarenbeek et al. 2015).

The new generations of biosensors have shown that distinct subcellular domains, i.e. the plasma membrane, the bulk cytosol, the nucleus and other specialised compartments such as synapses or t-tubular regions, display markedly different cAMP kinetics and amplitudes: the response is faster at the membrane than in the cytoplasm, and the nucleus sustains a pool that is kinetically distinct from that of the cytosol (DiPilato, Cheng, and Zhang 2004); (Terrin et al. 2006); (Lin et al. 2023), with nuclear PKA activity governed by dedicated microdomains and local synthesis (Clister et al. 2019); (Pizzoni et al. 2023). Population and whole-cell epifluorescence readouts, such as microplate-reader assays, integrate the FRET signal over the entire cell and average across large numbers of cells; they may therefore superimpose these mechanistically distinct domains. Confocal FRET imaging of single living cells overcomes these limitations. By optically sectioning the cell and selecting cytosolic regions of interest, it provides both enhanced sensitivity and the spatial resolution required to report the actual free cytosolic cAMP concentration.

The compartmentalisation of cAMP is shaped not only by phosphodiesterases, which locally degrade the messenger and thereby limit its spread and generate confined cAMP gradients (Zaccolo and Pozzan 2002); (Terrin et al. 2006), but also by high-affinity cAMP-binding proteins that act as intracellular buffers. In the 1970s, Beavo, Bechtel and Krebs established that high-affinity cAMP-binding sites, principally the PKA regulatory subunit, are present at concentrations comparable to cAMP itself, so that binding buffers the total cellular pool (Beavo, Bechtel, and Krebs 1974), though they argued this made spatial compartmentalisation unnecessary. In parallel, Brunton and colleagues provided the first evidence that cAMP and PKA activity are functionally compartmentalised in intact heart, where different hormones eliciting similar bulk cAMP produced distinct downstream responses (Hayes et al. 1979); (Beavo and Brunton 2002). The current view to explain how this can be achieved is that buffered-diffusion mechanistically underpins cAMP compartmentalisation: signalling nano- and microdomains sustain local concentrations that diverge from the global intracellular pool. Consistent with this, Agarwal, Clancy and Harvey used raster image correlation spectroscopy of a fluorescent analogue (φ450-cAMP) to measure a cAMP diffusion coefficient of 9.7 ± 1.6 μm²/s in myocytes, far slower than free diffusion and sufficient to sustain localised gradients (Agarwal, Clancy, and Harvey 2016). Using a different analogue, Bock, Annibale and colleagues later showed directly that cAMP undergoes buffered diffusion, effectively hopping with high diffusion rate between binding sites, with most resting intracellular cAMP bound to binding sites(Bock et al. 2020).

Besides the regulatory subunits of PKA, buffering proteins include the Popeye domain-containing proteins of striated muscle (Froese et al. 2012) and the cyclic-nucleotide-gated and hyperpolarisation-activated (CNG/HCN) channels (Biel and Michalakis 2009), each of which sequesters cAMP in proportion to its abundance and affinity. This principle has also been exploited deliberately: genetically encoded buffers have been engineered to raise cellular buffering strength and probe cAMP function, most notably the “cAMP sponge” built from the high-affinity cAMP-binding carboxy-terminus of the PKA RIβ regulatory subunit, which selectively binds cAMP. When expressed, it suppressed agonist-evoked cytosolic cAMP and downstream PKA activation as reported by FRET(Lefkimmiatis et al. 2009). These studies establish that augmenting cAMP-binding capacity is a valid strategy for interrogating cAMP dynamics. Here we take an analogous but native approach by overexpressing full-length PKARIα, which, unlike a soluble sponge, additionally partitions into phase condensates.

Beyond its canonical role in the PKA holoenzyme, PKARIα has been shown to form cytoplasmic micro-puncta that have been identified as biomolecular condensates arising through liquid–liquid phase separation (Zhang et al. 2020); (Mandrup et al. 2025; Hardy et al. 2024). The abundance of these condensates is increased by cAMP, most clearly upon forskolin-driven elevation of the messenger, and they constitute sites of PKA activity, that can further recruit the catalytic subunit (PKA-C) (Hardy et al. 2024). Upon adrenergic stimulation with isoproterenol their number first increases and then decreases modestly, consistent with a dynamic, cAMP-responsive compartment. Using targeted biosensors, Zhang and colleagues could show that these condensates are critical for maintaining local cAMP compartmentalisation around individual phosphodiesterases (Zhang et al. 2020).

While these studies established PKARIα condensates as regulators of local cAMP nanodomains, it remains unclear what the characteristics of this buffer are. Is the abundance of PKARIα droplets affecting free cAMP levels, i.e. these droplets act as irreversible sinks, or is the buffer instead reversible? How does the overall abundance of PKA droplets govern the cell-wide kinetics of free cytosolic cAMP evoked by a physiological stimulus, such as an adrenergic stimulus? To address these unanswered questions, we combine here confocal EPAC S^H187^ FRET biosensing in single HEK293 cells expressing endogenous or overexpressed PKARIα, across sustained and transient β-adrenergic stimuli, with a minimal kinetic model of buffered cAMP.

We find that PKARIα overexpression does not lower resting cytosolic cAMP but instead modestly increases it; raising PKARIα levels furthermore buffers the isoproterenol-evoked cytosolic cAMP transient, attenuating and delaying its rise while leaving the eventual steady-state concentration largely unchanged. Finally, using condensate dissolution together with kinetic modelling, we show that this buffering depends on the phase-separated state of PKARIα and is well described by a large, capacity-limited reversible buffer. Our data suggest the intriguing possibility that PKARIα within condensates has a lower cAMP binding affinity than its cytosolic counterpart, allowing it to remain unbound and able to buffer transient, ligand evoked, cAMP increases.

## Results

To test whether regulatory subunit Iα (RIα) of the Protein Kinase A (PKA) forms phase separated bodies that can buffer free cytosolic cAMP levels, we loaded cells overexpressing PKARIα with the fluorogenic dye 8-FDA-cAMP, which we characterised previously (Bock et al. 2021). Within the cell, Fluorescein Diacetate (FDA) is de-esterified to fluorescein (F), leading to green fluorescent 8-F-cAMP. **Figure 1A** shows that both control cells and overexpressing cells display microscopic puncta, and interestingly the number of such puncta is significantly increased in cells overexpressing PKARIα (**Figure 1B**). Similar puncta were originally described by Zhang et al using GFP tagged PKARIα and identified as phase condensates (Zhang et al. 2020). The observation that upon stimulation with isoproterenol the 8-F-cAMP puncta disappear (**Supplementary Figure 1A**) supports the notion that they represent bona-fide PKARIα binding sites. Zhang et al further used targeted biosensing to monitor the effect of disrupting these phase condensates on local cAMP nanodomains around individual phosphodiesterases, concluding that PKARIα were critical for maintaining cAMP compartmentalisation.

**Figure 1:**
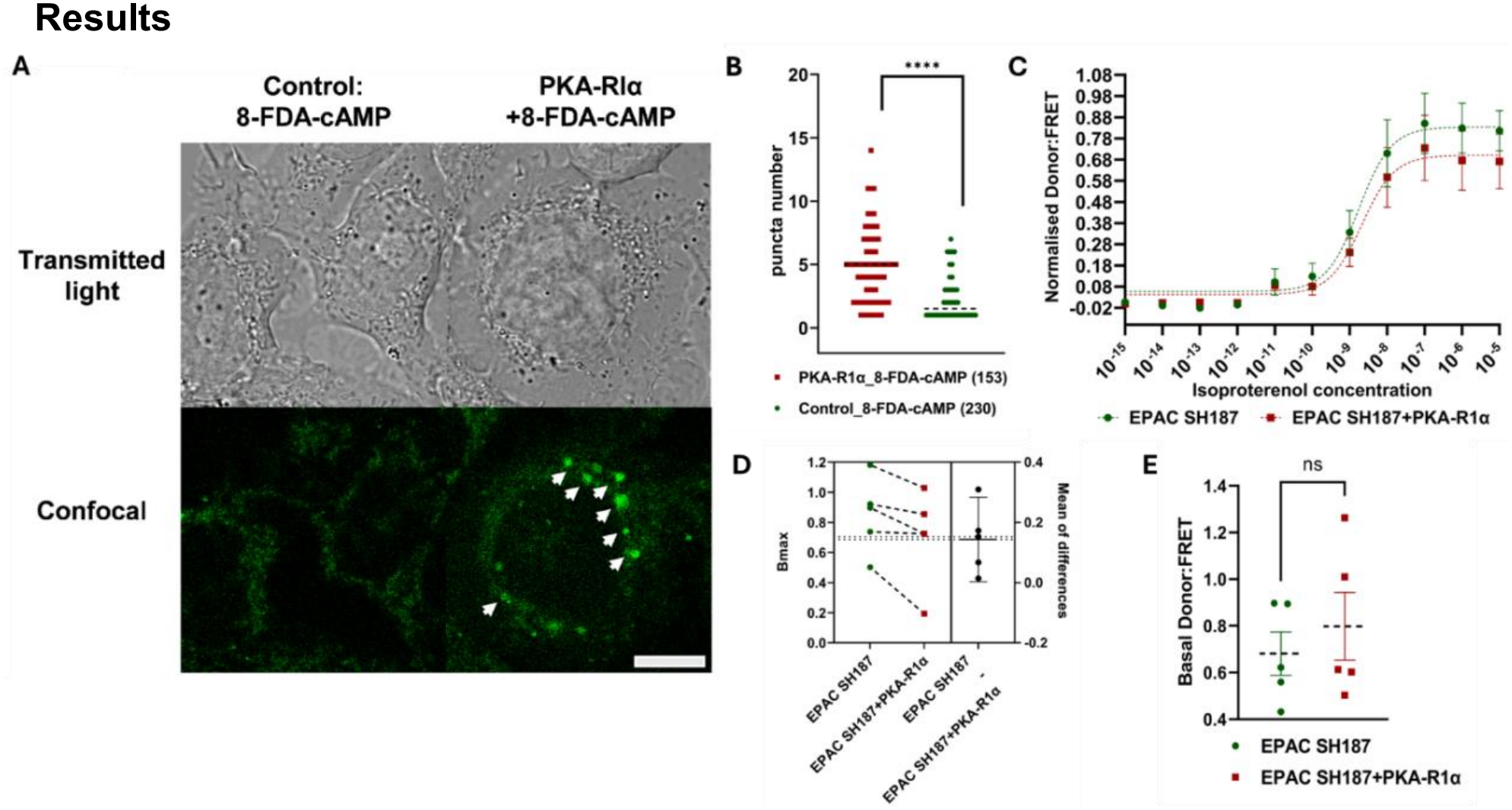
Full length PKARI*α* expression impacts cellular cAMP levels. **A)** Confocal microscopy images of PKARIα microscopic puncta in the cytosol of HEK293 cells identified loading the cells with 10 µM 8-FDA-cAMP. PKARIα binds 8-F-cAMP and cells overexpressing PKARIα display more microscopic puncta (white arrows) than control cells. Scale bar is 10 μm. **B)** Quantification of 8-F-cAMP puncta seen in control and cells overexpressing PKARIα. The mean is a black line in each of the conditions. Data represent n= 153 (PKARIα_8-F-cAMP) and 230 (Control_8-F-cAMP) cells from N= 4 and 3 independent biological replicates, respectively. Unpaired t-test with Welch’s correction, p <0.0001. **C)** Concentration-response curve displaying normalised donor:FRET response to isoproterenol stimulation measured after 10-15 minutes. Error bars represent s.e.m., calculated for N= 5 experiments having 50,000 cells/well, an average of 4 wells for every dose of isoproterenol per experiment. Using non-linear fit, the EC50 for EPAC S^H187^ and EPAC S^H187^+PKARIα is 1.75 nM and 2.1 nM respectively. **D)** Bmax for paired EPAC S^H187^ and EPAC S^H187^+PKARIα concentration curves and the mean difference is estimated here. Average Bmax for EPAC S^H187^ is 0.83 ± 0.15 and that of EPAC S^H187^+PKARIα is 0.7 ± 0.18. Paired t-test assessed p value of 0.047 (*). **E**) Constitutive cAMP levels in control (green) and PKARIα overexpressing cells (red) are reported by basal donor:FRET ratio values. Data points in panel **D** and **E** are analysed from the same N= 5 independent biological replicates as shown in panel **C**.

In order to better appreciate to what extent the increased expression of such cAMP buffer can affect free cAMP levels both at steady state as well as in response to an external stimulus, we set to monitor their response to stimulation of endogenously expressed β-ARs in HEK293 cells using FRET biosensing. Here we expressed the FRET biosensor EPAC S^H187^, and monitored FRET response in cells with and without overexpression of PKARI*α* using a plate reader. Comparison of the concentration-response curves indicates no major changes in EC50 upon isoproterenol stimulation (**Figure 1C, Supplementary Figure 1B**). On the other hand, Bmax values displayed a marked drop in all experiments (**Figure 1D**).

The measurements reported in **Figure 1C** are endpoint measurements conducted after 5 minutes from stimulation, that were further normalised between wells where no stimulus was added (basal), and wells where a saturating response with Forskolin (10 µM) and IBMX (100 µM) was elicited. When comparing basal cAMP values between control cells (labeled throughout as EPAC S^H187^) and those overexpressing PKARI*α* (labeled throughout as EPAC S^H187^+PKARI*α*), it was possible to observe that constitutive levels of cAMP are not resolvable at ensemble level between the two conditions (**Figure 1E**).

If the concentration responses are now repeated at a later timepoint, namely 10 minutes after β-adrenergic stimulation, the differences in Bmax become less prominent between the two groups (**Supplementary Figure 1 C,D**).

Overall, these results indicate that PKARI*α* overexpression leads to the formation of cAMP-binding microscopic puncta, compatible with the hypothesis of PKARI*α* condensates. They also suggest PKARI*α* does not have a substantial effect on constitutive cAMP levels, overall suggesting a reversible buffer mechanism. PKARI*α* furthermore appears to have a moderate effect at blunting β-adrenergic-mediated cAMP increases, at least in terms Bmax values, but these effects appear to wane over time. However, plate reader measurements are ensemble averages of tens of thousands of cells, that not only lack the ability to monitor cell to cell heterogeneity and integrate signal from all cellular compartments where the sensor is expressed.

To shine further light on these observations, we moved to single cell measurements focusing on cAMP readouts specifically from the cell cytosol. To do so, we conducted FRET biosensing experiments in HEK293 cells expressing the EPAC S^H187^ biosensor using a confocal microscope, which provides enhanced sensitivity and spatial resolution with respect to common epifluorescence readouts (**Figure 2A**). FRET emission was also collected from the nucleus of the corresponding cells, indicating no significant differences in amplitude of free cAMP levels.

**Figure 2:**
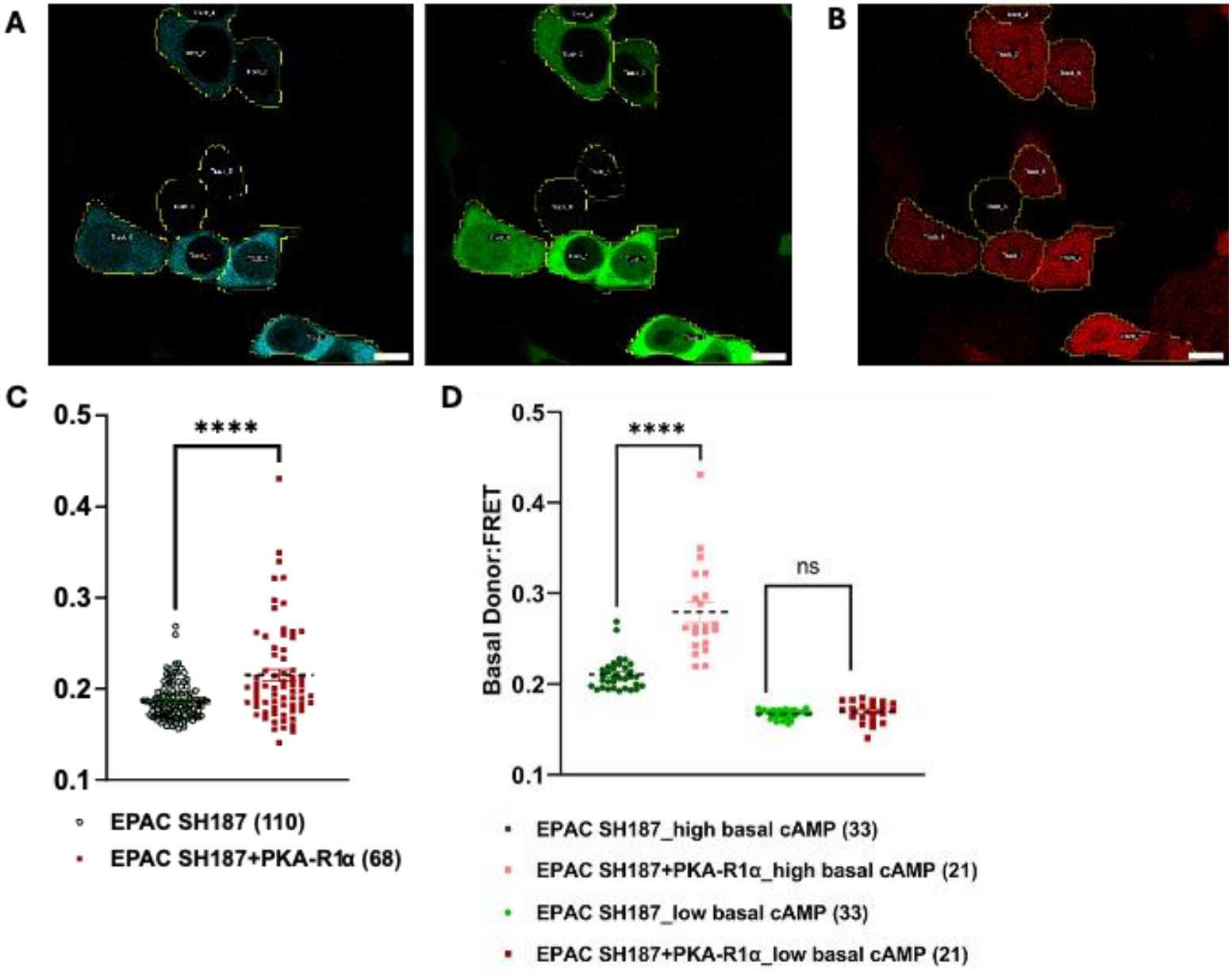
Constitutive cAMP levels from single cell FRET biosensing. **A)** The emission signals from the donor (cyan) and FRET (green) channels. Due to variability in transfection efficiency, the expression levels of the EPAC S^H187^ biosensor also vary among the cells. Over time, due to the addition of adrenergic stimuli, the fluorescent intensity of donor emission increases, whereas that of FRET decreases and this is measured quantitatively using the ROI selections for whole cells and subcellular compartments. **B)** The mCherry reporter confirms co-expression of the PKARIα along with the biosensor. **C)** Basal cAMP concentration from individual cytosol cell measurements (Donor:FRET signal increases as free cAMP increases). Data shown are mean ± s.e.m. for n= 110 (EPAC S^H187^) and 68 (EPAC S^H187^+PKARIα) cells from N= 6 and 4 independent biological replicates respectively. Unpaired t-test with Welch’s correction, p <0.0001. **D)** Basal cAMP concentration as collected within the categorised upper 30% (high basal cAMP) and lower 30% (low basal cAMP) groups of individual overexpressed cells co-expressing EPAC S^H187^ and PKARIα (pink and red) or control cells expressing only EPAC S^H187^ biosensor (green) seen in **C**. Unpaired t-test with Welch’s correction assessed p <0.0001 for comparison of high basal cAMP and 0.34 for low basal cAMP between EPAC S^H187^ and EPAC S^H187^+ PKARIα.

FRET was carried out using a sensitised emission approach and the signal from individual cells was collected using the Trackmate ImageJ plugin (Ershov et al. 2022) (Stringer et al. 2020) which allows monitoring the average fluorescence intensity in the cytosol of the cells by automatically identifying the contour of each cell in every frame of the recorded movie (**Figure 2B**).

We first monitored constitutive (basal) cAMP levels (**Figure 2C**). These values show that overexpression of PKARIα does not decrease free cAMP levels. In fact, it increases them slightly but significantly. As illustrated in **Figure 2D**, if one compares the free cAMP of both lower and upper quantiles of the cells across control and PKARIα overexpression, it appears that cells displaying overall higher constitutive cAMP levels have more cAMP in PKARIα overexpression cells than in cells that express only the EPAC S^H187^ biosensor.

In order to interpret these data, we first note that in the schematic scenario where cAMP is generated by sources (Adenylyl Cyclases) and degraded by sinks (Phosphodiesterases) and a reversible buffer (PKARIα) is present, then steady state free cAMP levels are not expected to be regulated by the amount of buffer present (SS traces in **Supplementary Figure 2A,B**), unless until extreme levels of buffer overexpression (20x endogenous) are established. Moreover, the fractional occupancy of the buffer is ultimately regulated by its affinity (k_d_) for cAMP (**Supplementary Figure 2C**), leading to a spare buffering capacity *θ* that is related to the K_d_ of the binding sites by the relation 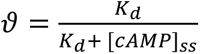.

What could therefore cause the observed increase in free cAMP levels? A possibility is an indirect impact of the buffer on the rate of synthesis or degradation of cAMP, as PDE4 phosphorylation by PKA catalytic subunits is known to enhance its catalytic rate (Mika and Conti 2016).

The observation that constitutive cAMP levels are not reduced by overexpressing PKARIα is consistent with the notion that overexpressed PKARIα, including at least in part that within puncta (based on the observations reported in **Figure 1A**), continues to behave as a reversible buffer. Going back to our model, and taking into account also receptor desensitization (Violin et al. 2008), we can see that the hallmark of a reversible buffer would be a depression of the transient free cAMP peak in response to a stimulus (**Supplementary Figure 2D**).

To test this prediction, we set to measure the kinetics of cAMP levels (i.e. donor:FRET response) as a function of time from a β-adrenergic stimulus in HEK293 cells expressing either endogenous levels or overexpressed levels of PKARI*α*. Based on the results presented in **Figure 1C**, we decided to initially apply an approximately EC50 stimulus, namely 1 nM of isoproterenol.

The average donor:FRET signal, reflecting free cAMP levels in the cell, was recorded from multiple cells (n=40) in multiple (n=6) independent experiments and plotted as a function of time, with a temporal resolution of approximately 30 s (**Figure 3A, B**). Before averaging, the trace from each cell was normalised between basal readout (set equal to 0) and the maximal response observed using stimulation with 10 µM Forskolin and 100 µM IBMX (set equal to 1). **Figure 3C** shows that, upon a 1 nM stimulation, cells overexpressing PKARIα together with the FRET biosensor (red trace, throughout) display a blunted response with respect to cells expressing the biosensor alone (green trace, throughout). The difference is more prominent right after the stimulus, up to about 300 s (5’), and becomes less marked afterwards **(Figure 3C)**. The ratio of the two signals highlights a clear initial peak in the relative cAMP response (**Figure 3D**), albeit at longer times the two responses appear to converge. This convergence matches our model prediction that at equilibrium a reversible buffer does not have a major impact on free cAMP levels (**Supplementary Figure 2D**). This effect is still visible when a stimulation of 10 pM isoproterenol is provided (**Supplementary Figure 3A, B**). Albeit blunted with respect to the 1 nM stimulus traces (**Supplementary Figure 3C)**, the 10 pM response still displays a detectable peak in ratio between the cells expressing only the FRET biosensor and those also coexpressing PKARIα (**Supplementary Figure 3D)**.

**Figure 3:**
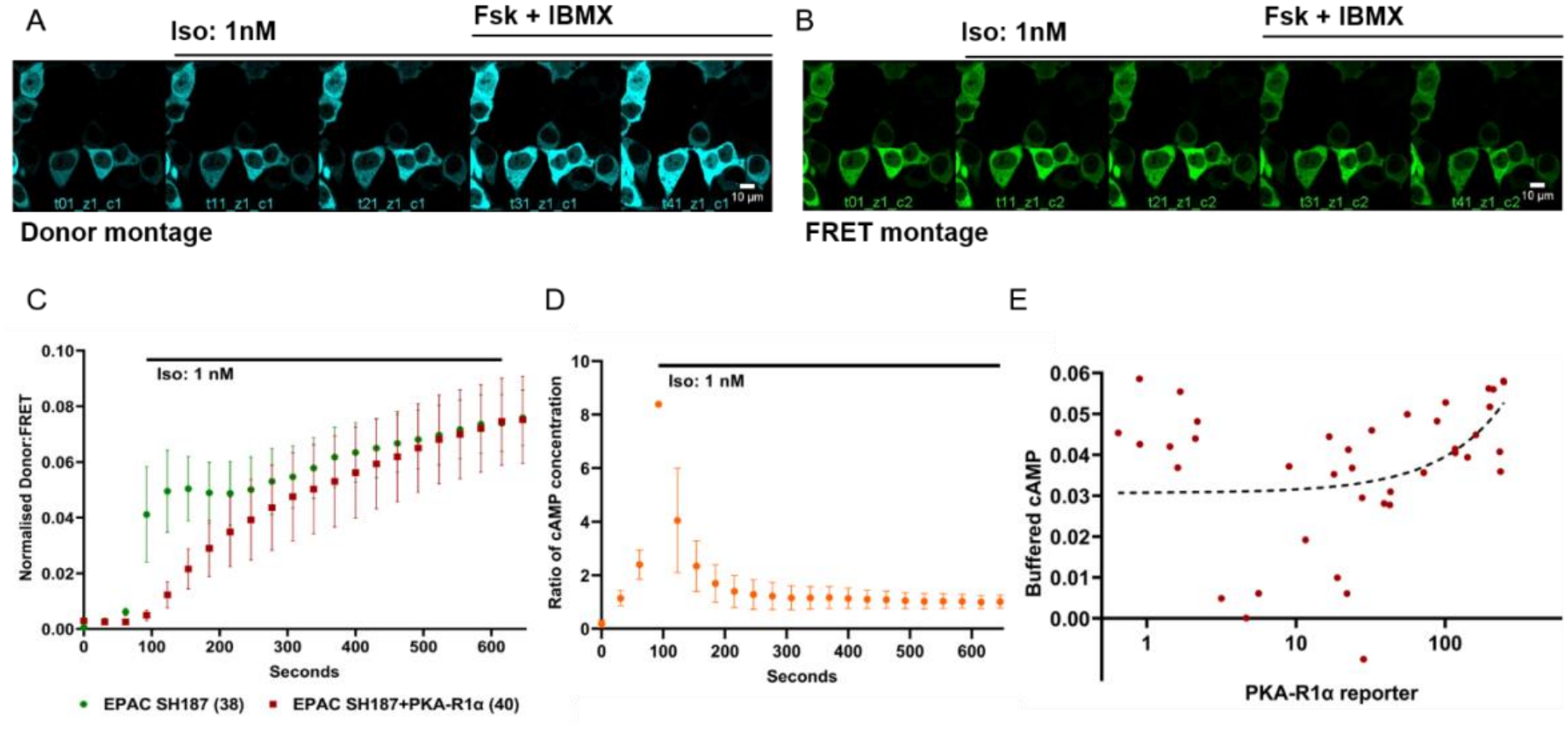
Kinetic cAMP levels in single HEK293 cells overexpressing PKARIα in response to a β-adrenergic stimulus. Montage of confocal images of cells transfected with EPAC S^H187^ FRET cAMP biosensor as seen in the **A)** donor and **B)** FRET channels subject to 1 nM isoproterenol stimulation at frame 11 and Forskolin + IBMX at frame 41. Cells are excited with 405 nm excitation. Donor fluorescence is collected between 450-490 nm, whereas FRET signal is measured between 520-570 nm. **C)** Confocal FRET measurements of subcellular cAMP kinetics in PKARIα overexpressed cells (red plot) in comparison with cells expressing only EPAC S^H187^ FRET biosensor (green plot). PKARIα buffers cAMP surge after addition of 1 nM Isoproterenol and hence lowers free cAMP level as compared to control cells expressing only the biosensor. Error bars represent s.e.m. for n= 38 (EPAC S^H187^) and 40 (EPAC S^H187^+PKARIα) cells from N= 6 independent biological replicates. **D)** Corresponding ratio of average cAMP response between HEK293 cells expressing only the biosensor and those co-expressing PKARIα as seen in panel **C**. **E)** Dependence of the amount of buffered cAMP (difference in FRET ratio) on the expression level of the PKARIα, based on the intensity collected from the mCherry fluorescent reporter. Data points represent n= 40 cells from N= 6 independent biological replicates. Simple linear regression fit for the slope assessed p value of 0.0057.

The peak observed in **Figure 3D** (and **Supplementary Figure 3D**) in the transient response to isoproterenol stimulation further indicates that the cells expressing PKARIα retain significant spare buffering capacity: overall a 3-fold reduction in peak cAMP response is observed. As expected, the *transient* buffering effect (buffered cAMP) is more pronounced the more PKARIα is expressed by the cells **(Figure 3E).**

In this context, we also verified that *constitutive* cAMP levels did not correlate either with PKARIα overexpression (using the mCherry reporter signal) nor with the level of expression of the EPAC S^H187^ biosensor. The absence of any correlation of constitutive cAMP levels with the expression of the biosensor (**Supplementary Figure 4A**) indicates that the biosensor expression does not disturb our readouts. We shall note here that PKARIα has a much higher cAMP affinity (∼1-10nM level) (Schweinsberg et al. 2008) compared to the biosensor (∼1-10µM level (Anderson et al. 2015)). The absence of an obvious dependence of constitutive cAMP levels with respect to PKARIα expression levels (**Supplementary Figure 4B)** confirms that basal cAMP levels are maintained roughly at the same level independent of the amount of buffer that is available (**Supplementary Figure 2A**). If the mechanism resulting in increased cAMP levels in PKARIα cells is caused by sequestration of available PKA catalytic subunit, this means that it occurs at low RIα overexpression, i.e. it is saturable.

We reasoned that if the difference in the β-adrenergic response between PKARIα overexpression and control cells is caused by the available buffering capacity, then, the effect should be amplified if the adrenergic challenge is of a shorter duration and not sustained over time. In order to achieve this effect, we stimulated our cells with either 10 pM or 1 nM isoproterenol, immediately followed (30 s later) by perfusing with a saturating concentration of propranolol (10 µM), a β-AR antagonist. This should lead to substantial displacement of the isoproterenol from the β-AR within a minute or so, providing the logical equivalent of a pulsed stimulation.

The PKARIα buffering effect becomes more prominent when a stimulation with 1 nM isoproterenol is applied and displaced shortly after by a propranolol (**Figure 4A**). In cells expressing only the EPAC S^H187^ biosensor, an initial peak in free cAMP is followed by another increase (after 400s), consistent with either receptor resensitization or possibly endosomal signaling. Instead, in cells overexpressing PKARIα, the isoproterenol response is completely blunted (**Figure 4A**). These data suggest that the isoproterenol-induced cAMP peak is effectively absorbed by the buffer, thus indicating that in the presence of brief, sub-EC50 stimuli, increased PKARIα buffering strength can completely absorb the cytosolic cAMP originating from an adrenergic stimulus.

**Figure 4:**
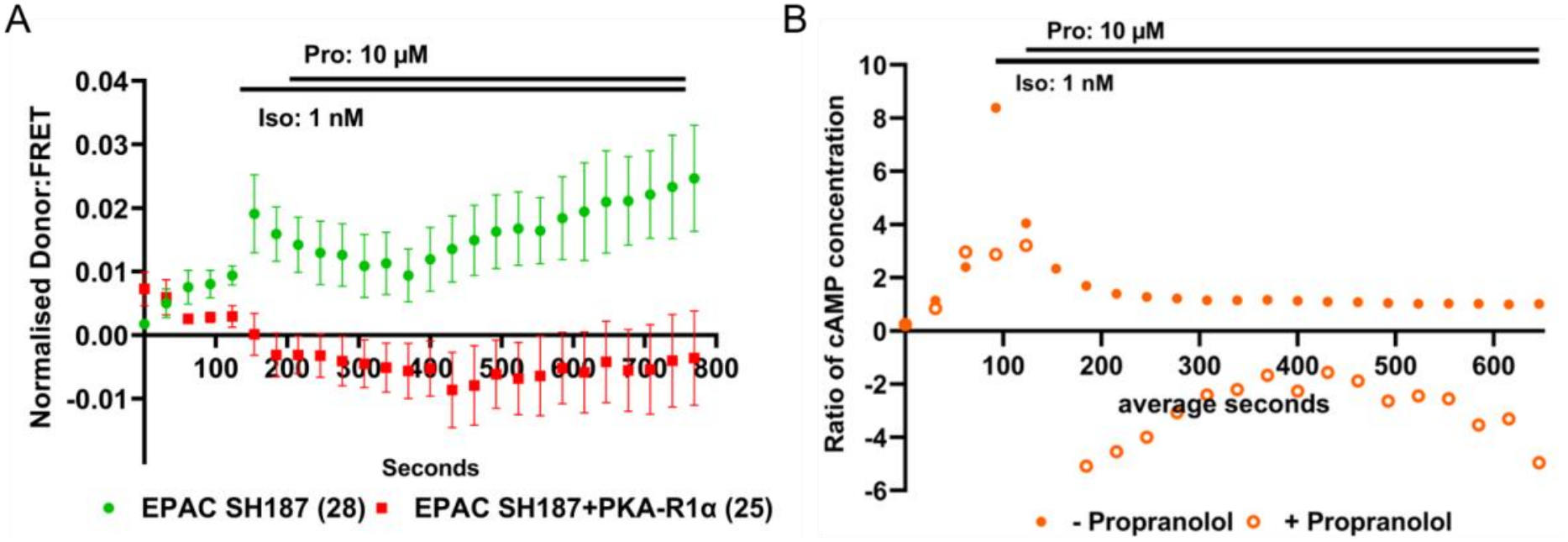
Effect of PKARIα buffering upon transient adrenergic stimulation. **A)** Confocal FRET measurements of subcellular cAMP kinetics in PKARIα overexpressing cells (red plots) in comparison with cells expressing only the EPAC S^H187^ biosensor (green plots) as an effect of 1 nM ligand stimulation followed by propranolol treatment (10 µM) on cAMP buffering. Free cAMP concentration determined against frame acquisitions with approx. 30 seconds time interval. Propranolol was added to the wells within the next 30 seconds of Isoproterenol stimulation. Error bars represent s.e.m. for n= 28 (EPAC S^H187^) and 25 (EPAC S^H187^+PKARIα) cells from N=3 independent biological replicates. **B)** Corresponding ratio of average cAMP response between HEK293 cells expressing only the biosensor and those co-expressing PKARIα as a response to propranolol as seen in panel **A**.

The data presented so far point to a complex regulation of the buffering mechanism, indicating that the PKARIα expression level does not affect basal free cAMP by direct buffering (albeit it appears to infuence it indirectly via the PKA/PDE axis), but retains capacity for further buffering in response to transient cAMP increases such as those caused by β-adrenergic stimuli. This is ultimately controlled by the affinity of the buffer towards cAMP. In our model (**Supplementary Figure 2**), we assumed a k_d_ of 10 nM or larger for cytoplasmic PKARI*α*. Anything substantially lower than this would lead to buffer saturation already in the basal state, removing any capacity to absorb any further transient increases in cAMP. This value sits at the higher end of what is reported for PKARIα (literature values placing it at ∼1-15 nM), which may hint at a different (lower) cAMP affinity of the regulatory subunit within the phase condensates.

In order to determine whether the transient buffering capacity observed from the data in **Figure 3** and **Figure 4** is indeed caused by PKARIα being organised within phase condensates, we proceeded to verify if chemical disruption of cellular phase condensates would affect the kinetic of free cAMP production in cells subject to adrenergic stimulation. We treated cells using 1,6-hexanediol, a compound reported to effectively disrupt PKARIα condensates. We identified a working concentration of 5% by titrating the compound between 2.5% and 10% and selecting a concentration that stopped short of causing cell death (**Supplementary Figure 5A,B).**

Addition of 5% 1,6-hexanediol (hex) leads to substantial drop, albeit not a complete abolishment, in the number of observed puncta, especially in cells overexpressing PKARIα (**Figure 5A,B**). We then tested whether the addition of 5% 1,6-hexanediol would lead to changes in cAMP readouts, either caused by actual alterations in cAMP levels (1,6-hexanediol has been shown to impact kinases and phosphatases activity (Düster et al. 2021)) or affect the FRET biosensor conformational equilibrium. Interestingly, our data indicate that while upon addition of 5% 1,6-hexanediol donor:FRET levels increase, they do subsequently revert to a stable baseline within approximately 30 minutes (**Supplementary Figure 5C**). This value thus sets the lower boundary of incubation time of the cells with the compound. At the same time, we observed a drop in maximal donor:FRET response upon Fsk + IBMX stimulation (from 0.4 to 0.02 in FRET ratio). Overall these data suggest that biosensor response is not impaired, but the signaling cascade at the level of adenylate cyclase cAMP production may be.

**Figure 5:**
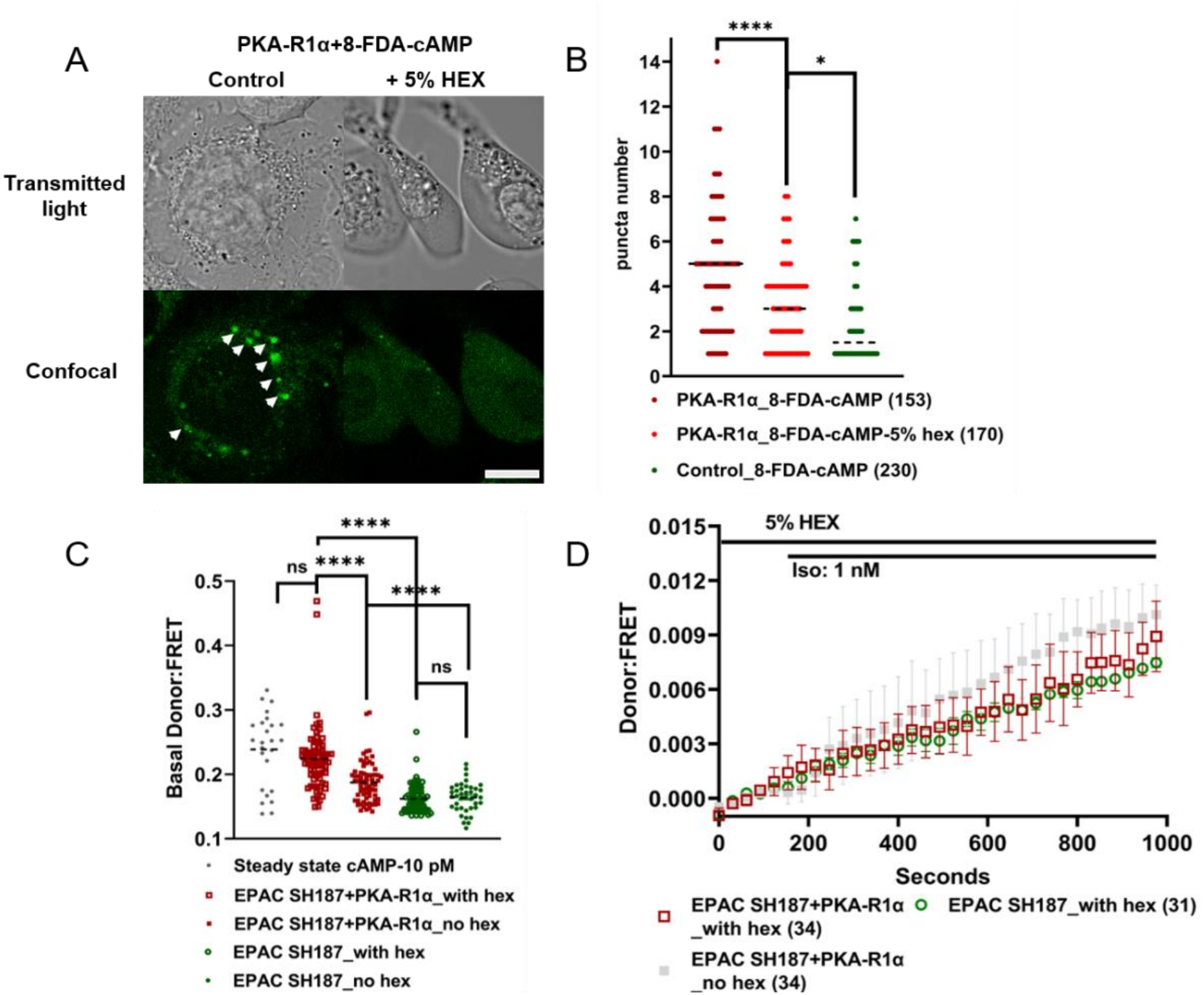
Effect of disrupting PKARIα phase condensates on cAMP kinetics. **A)** Confocal images of 8-FDA-cAMP signal from PKARIα overexpressed and control cells before and after treatment with 5% 1,6-hexanediol. The puncta seen in the over-expressed cells is evident, suggesting possible control of PKARIα on 8-FDA-cAMP molecules. **B**) Quantification of puncta seen in PKARIα overexpressing cells after disruption with the 5% 1,6-hexanediol. Data represents n= 153 (PKARIα_8-FDA-cAMP), 170 (PKARIα_8-FDA-cAMP-5% hex) and 230 (Control_8-FDA-cAMP) cells from N= 4, 3 and 3 independent biological replicates respectively. Unpaired t-test with Welch’s correction analysed p <0.0001 between PKARIα_8-FDA-cAMP and PKARIα_8-FDA-cAMP-5% hex whereas between PKARIα_8-FDA-cAMP-5% hex and Control_8-FDA-cAMP is 0.03 (*). **C)** Basal cAMP concentration from individual cell measurements with and without hexanediol treatment (from left, column 2-5) and comparison with steady state cAMP level in adrenergic stimulated PKARIα overexpressed cells (column 1). Means (dashed lines) and **(from left to right)** data points are collected from n= 25, 73, 68, 68 and 40 cells from N= 4, 4, 4, 3 and 3 independent experiments respectively. Unpaired t-test with Welch’s correction analysed p value of 0.66 between EPAC S^H187^_with hex (green hollow circle) and EPAC S^H187^_no hex (green solid circle) and a value of 0.36 between EPAC S^H187^+PKARIα_with hex (red hollow square) and steady state cAMP-10 pM (grey). For others, the p <0.0001. **D)** Confocal single cell FRET measurements of cAMP kinetics as an effect of 5% 1,6-hexanediol pre-treatment (hollow green circles for control cells and hollow red squares for PKARI*α* overexpressed cells) as opposed to non-treated cells (solid green circles and red squares respectively) with 1 nM isoproterenol. Data are shown here as donor:FRET ratio increases with respect to baseline, set to 0 for all traces. Error bars represent s.e.m. for n= 34 (EPAC S^H187^+PKARIα_with hex), 34 (EPAC S^H187^+PKARIα_no hex) and 31 (EPAC S^H187^_with hex) cells from N= 3, 3 and 2 independent biological replicates respectively.

We thus set to quantify steady state cAMP levels after the observed disruption of the PKARIα puncta using raw donor:FRET values and not the values normalised to maximal response. We observe a substantial increase of free quasi-steady state cAMP levels (levels reached upon 30’ stimulation with hex in cells overexpressing PKARIα (**Figure 5C**). This may depend on the additional impairment of Phosphodiesterase activity caused by hex reduction of kinase activity, along the lines of what we observed in **Figure 2C**. In PKARIα overexpressing cells hexanediol addition is roughly equivalent-in terms of elevation of free cAMP levels-to a sustained 10 pM adrenergic stimulus (**Figure 5C**).

We then turned to the effect of an adrenergic stimulation in cells pretreated with hexanediol. We compared the behaviour of cells treated with hexanediol expressing either the EPAC S^H187^ or EPAC S^H187^ + PKARIα, to single out the effect of PKARIα overexpression when phase condensates are disrupted. The FRET traces (normalised in this instance so that the baseline value is equal to 0, in order to compare free cAMP increases) of PKARI*α* overexpressing cells become indistinguishable from those expressing only the fluorescent biosensor upon a 1 nM isoproterenol stimulation **(Figure 5D)**. When a sub-EC50 stimulus (10 pM) is applied, the free cAMP traces associated to the two conditions also become indistinguishable **(Supplementary Figure 5E)**. This confirms that PKARI*α* phase condensates play a role in regulating free cAMP levels in response to an EC50 or sub EC50 adrenergic stimulus

## Discussion

Protein kinase A is the principal effector of cAMP in eukaryotic cells. The inactive holoenzyme comprises two regulatory (R) and two catalytic (C) subunits, and the two cyclic-nucleotide-binding domains (CNB-A and CNB-B) present in each R isoform (RIα, RIβ, RIIα, RIIβ) bind cAMP with a defined order, cAMP first occupying the high-affinity CNB-B site and then CNB-A (Øgreid and Døskeland 2001). Among the isoforms, RIα presents the highest apparent affinity for cAMP, in the low nanomolar range, so that its occupancy can track even small shifts in free cAMP abundance (Herberg, Taylor, and Dostmann 1996). This makes RIα the dominant candidate for the high-affinity binding sites that were recognised half a century ago to be present at concentrations comparable to cAMP itself (Beavo, Bechtel and Krebs 1974 (Beavo, Bechtel, and Krebs 1974), and which underlie the buffered diffusion of the messenger subsequently demonstrated directly in living cells (Bock et al. 2020).

We therefore chose to manipulate cellular buffering capacity using full-length wild-type PKARIα, which retains the dimerisation/docking (D/D) domain and the flexible linker that connects it to CNB-A and CNB-B. This choice positions our work closer to real physiological settings than earlier work, namely the engineered “cAMP sponge” built on the RIβ carboxy-terminus (Steinhardt et al. 2009). The cAMP sponge provides binding sites but not the determinants of self-assembly, since deletion of the D/D domain or of the linker abolishes puncta formation. Moreover, the sponge is by construction a soluble, single-phase buffer. Full-length RIα, by contrast, additionally partitions into biomolecular condensates, and it is precisely the difference between these two states that our data address (Mandrup et al. 2025; Zhang et al. 2020).

We confirmed that PKARIα assembles into cytoplasmic puncta using a non-perturbative readout that requires no tag on the protein itself: loading cells with the fluorogenic analogue 8-FDA-cAMP, which is de-esterified intracellularly to fluorescent 8-F-cAMP and reports occupied cAMP-binding sites *in situ*. Puncta were detectable in control HEK293 cells, indicating that endogenous RIα organises into such structures, and are significantly more numerous upon RIα overexpression (**Figure 1B**). The displacement of fluorescence from the puncta by endogenous cAMP upon isoproterenol stimulation (**Supplementary Figure 1A**) establishes that they represent bona fide, exchangeable cAMP-binding sites rather than aggregates.

To follow free cytosolic cAMP with the required spatial selectivity we combined confocal single-cell FRET biosensing with automated cytosolic segmentation using the Cellpose model implemented in TrackMate. Whereas epifluorescence or plate reader readouts integrate over whole cells or over tens of thousands of cells at once, thus superimposing membrane, cytosolic and nuclear pools, our approach yields continuous, single-cell, compartment-resolved traces. To our knowledge this is the first application of continuous confocal FRET cAMP readouts combined with automated cytosolic segmentation (Hotchin et al. 2011; Harkes et al. 2021).

This approach allowed us to quantitatively monitor basal as well as ligand-evoked cAMP levels specifically in the cytosol of HEK293 cells. Basal cAMP levels do not appear to be depleted by PKARIα overexpression. Instead, they are modestly elevated. This is a direct consequence of the buffer being reversible: at rest the net binding flux is zero, so free cAMP is set by the balance of synthesis and degradation and cannot be lowered by the addition of binding sites, however abundant or avid (**Figure 2C, D**). The small increase we observe reports the effect of PKARIα into the signalling network it helps regulate: by sequestering the catalytic subunit, excess regulatory subunit reduces PKA-dependent phosphodiesterase activity and thus raises the basal set point of free cAMP. It is interesting to note in this context that Zhang et al, who used the ICUE2 cAMP sensor, observed no significant change in basal cAMP levels between cells expressing PKARI*α* and controls (Zhang et al. 2020). This may be caused by the different (lower) affinity of the ICUE2 towards cAMP than the EPAC S^H187^ that we used throughout our experiments, hindering the ability of the first sensor to monitor small increases of constitutive cAMP levels.

The effect of the buffer is instead very evident in the kinetic response to a cAMP-elevating stimulus. Raising PKARIα abundance attenuates and delays the rise of the isoproterenol-evoked cytosolic transient while leaving the concentration to which the system ultimately relaxes essentially unchanged (**Figure 3C,D**). Abundance and affinity of the buffer play distinct and non-interchangeable roles here. The affinity acts as a gate: the dependence of the number of sites available at rest *θ* on Kd is such that a buffer whose Kd falls appreciably below the resting concentration is pre-saturated contributing nothing to a subsequent transient irrespective of its abundance. That our cells retain substantial transient buffering therefore requires-according to our model (**Figure 2**)-an effective Kd at or above the upper end of the reported range for RIα, and constitutes an argument that the sites within condensates are not exclusively the nanomolar species measured for isolated soluble RIα. The total abundance (number of binding sites) grades the magnitude of the buffering and it determines how much of the transient cAMP elevation delivered by the stimulus can be intercepted before the reservoir fills. The weak, saturating dependence of buffered cAMP on expression level (**Figure 3E**) seems to confirm this. The prediction that a smaller transient should be absorbed more completely is confirmed under pulsed stimulation, where a brief sub-EC50 adrenergic stimulus terminated by propranolol blockade is essentially abolished in overexpressing cells (**Figure 4**), and the effect persists at 10 pM isoproterenol (**Supplementary Figure 3**). Buffering thus shapes the fast, transient component of the adrenergic response while leaving the slow, quasi-steady-state component intact.

Cell-wide disruption of phase-separated structures using 5% 1,6-hexanediol resulted in an overall increase in steady-state cAMP levels. Moreover, the immediate cAMP response to sub-EC50 and EC50 concentrations of isoproterenol in both cell populations (**Figure 5D**) indicates that any difference between PKARIα overexpression and control cells disappears. Since the overall amount of PKARIα subunits does not change upon puncta disruption, we can interpret these data either as an indication that cAMP can further partition in PKARIα droplets, leading to a net reduction in buffering availability once the puncta are dissolved, or as an indication that soluble PKARIα gains affinity for cAMP, becomes rapidly saturated at steady state, and therefore is unable to provide any further buffering to the adrenergic response. Both mechanisms would explain the collapse of both the +hexanediol 1 nM and 10 pM isoproterenol curves one on top each other. The first mechanism would seem to align with prior data from (Hardy et al. 2024), showing an increase in the number of PKARIα puncta upon Fsk/IBMX stimulation. The second mechanism would imply that condensation pushes PKARIα into an overall lower affinity conformation for cAMP.

Taken together these observations suggest that cells may adjust the temporal fidelity of their adrenergic response simply by regulating condensate abundance, thus enhancing or quenching their sensitivity to transient stimuli, while preserving the steady-state signalling set point that sustained agonist exposure would reach.

## Author contributions

P.A. designed research; D.B. and P.A. performed research; D.B. and P.A. data analysis; D.B. graphical analysis and visualisation; P.A. and D.B. wrote the manuscript; P.A. funding acquisition and project supervision.

## Data Availability Statement

The source data underlying all main and supplementary figures in this study have been deposited at Zenodo under DOI 10.5281/zenodo.24403103 and are publicly available as of the date of publication. The EPAC-SH187 and EPAC-SH188 biosensors are available from Addgene (plasmids #170348 and #170349). The full-length mCherry-PKARIα construct is available from the corresponding author on reasonable request.

## Code Availability Statement

The IgorPro source code for the kinetic model of buffered cAMP (cAMP_buffer_simulation_15.ipf), together with the Python scripts used for ODE-based model verification, parameter estimation and figure generation, has been deposited at Zenodo under DOI 10.5281/zenodo.24403103 and is publicly available as of the date of publication.

## MATERIALS AND METHODS

### CELL CULTURE AND TRANSFECTION

The immortalised Human embryonic kidney (HEK293) cells are cultured in Dulbecco’s Modified Eagle Medium (DMEM) high glucose media supplemented with 10% FBS(1X) and 1% Penicillin/Streptomycin (P/S, 1X) antibiotics. They are passaged periodically every 3 days, when the confluency reaches 50-60% in a T-25 flask. A starter culture of around 20,000 cells is used for the next batch of cells. These are then incubated in a cell culture incubator where the temperature is maintained at 37°C and the CO_2_ level at 5%.

For bioimaging, Live cell imaging media, consisting of a final 140 mM NaCl, 2.5 mM KCl, 1.8 mM CaCl_2_, 1 mM MgCl_2_, 20 mM HEPES buffer and DI water to make a final volume of 500 mL stock is prepared and stored at 4°C. Fresh 1M HEPES stock solution is adjusted to a pH of 7.4 with NaOH to make it quicker to prepare batches of live cell imaging solution. Final millimolar concentrations of each component are as stated in the formulation sheet for Molecular Probes Live Cell Imaging Solution (A14291DJ).

### PLASMID CONSTRUCTS

#### a. cAMP FRET biosensor

The FRET cAMP sensor Epac S^H187^ biosensor (deposited by Kees Jalink lab at Addgene, #170348) consists of the single point-mutated cAMP-binding domain of the Epac1 protein (Q270E) which is genetically fused with a CFP and a YFP fluorophore at its two ends. FRET is observed when the donor mTurquoise2 (CFP) fluorophore attached to one terminal of the Epac excites the acceptor cp^173^Venus (YFP) fluorophore attached to the other terminal when excited with the 405 nm wavelength. The Epac S^H188^ biosensor (Addgene #170349) has the wild type Epac1 domain along with the same fluorescent pairs. The donor emission peak is seen in the range of 450-490 nm and the acceptor emits out fluorescence at a range of 520-570 nm. When cAMP binds to the Epac domain of the biosensor it causes a conformational change in the structure, resulting it to open and distance the fluorophores from each other. This phenomenon causes a gradual drop in the FRET signal as more cAMP binds to the biosensors.

#### b. PKA-R1α subunit

The PKA-R1α is developed using a mammalian gene expression vector in VectorBuilder. The hPRKAR1A (NCBI gene ID 5573) coding sequence is expressed under the CMV promoter along with SV40 late polyadenylation signal and a red fluorescent mCherry reporter under CMV promoter as well that localises all over the cells when introduced using Lipofectamine 2000 or PEI. The plasmid is amplified in NEB DH5α competent E.coli cells with ampicillin resistance. When excited using a 561 nm laser, the mCherry gets excited and the transfected cells can be distinguished by their expression in a confocal microscope.

### DRUGS AND DILUTIONS

#### a. Isoprenaline hydrochloride

also known as Isoproterenol (Iso) (mw: 247.72 g/mol) is a β_2_-AR agonist whose binding results in an increase in intracellular cAMP level. The stock solution is made at 100 mM from a powder form, with the live cell imaging media and further serially diluted to obtain 1 nM and 0.01 nM concentrations that are used for the experiments. The drug dilutions are made fresh just before the experiment and stored at 4°C to achieve high efficacy and is brought to room temperature when added to the cells.

The Iso doses were added during the confocal imaging by perfusion, typically after ∼ 100 seconds (the 4^rth^ frame). It is followed by the addition of Forskolin and IBMX that saturate the cAMP level in the cell.

#### b. Forskolin-IBMX

Forskolin and 3-isobutyl-1-methylxanthine (IBMX) are used to saturate the cAMP levels in the live cells. 10 μM Forskolin and 100 μM IBMX are prepared using live cell imaging media from a stock of 10 mM prepared using DMSO respectively.

#### c. Propranolol hydrochloride

Propranolol hydrochloride (mw: 295.80 g/mol) is a non-selective beta-blocker that competitively binds to the β_2_-AR and blocks the action of Isoproterenol. 10 mM stock solution is prepared from the powder form using live cell imaging media and a concentration of 10 μM is used in the cells soon after the administration of isoproterenol.

### d. 1,6-Hexanediol

Hexan-1,6-diol (mw: 118.18 g/mol) is an aliphatic alcohol that dissolves the PKA-R1α puncta by interfering with the weak hydrophobic interactions essential for the formation of these liquid-liquid phase separated condensates. The cells are incubated with 5% for 30 minutes and then washed twice with PBS before imaging.

An overall list of reagents that are used for preparing the cell cultures for confocal bioimaging is listed in **Table 1**.

**Table 1:** The reagents used for preparing the cell cultures and their manufacturers.

| **Reagents** | **Manufacturers** |
|---|---|
| Dulbecco's Modified Eagle Medium (DMEM)(1X) | Gibco by Thermo Fisher Scientific |
| Poly-L-lysine solution (0.1% w/v in H2O) | Sigma Aldrich |
| Isoprenaline hydrochloride, 98% | Thermo Scientific |
| Forskolin | Merck by Sigma Aldrich |
| 3-Isobutyl-1-methylxanthine | Merck by Sigma Aldrich |
| Lipofectamine 2000 reagent | Invitrogen by Thermo Fisher Scientific |
| Opti-MEM Reduced Serum Medium | Thermo Fisher Scientific |
| µ-Slide 8 Well high glass bottom | IBIDI |
| (+/-)-Propranolol hydrochloride, 99% | Sigma Aldrich |
| 99% 1,6-Hexanediol | Sigma Aldrich |

### CELL PREPARATION FOR SINGLE CELL CONFOCAL MICROSCOPY

#### a. Cell counting and plating

For single cell confocal microscopy, we use the IBIDI µ-slide 8-well high glass bottom chambers, which have a maximum capacity of 300µl of media. An approximate number of 25,000-30,000 cells are counted using a Neubauer haemocytometer and plated for the experiments.

The bottom surface of the IBIDI wells is coated with 0.01% of PLL (Poly-L-Lysine) before plating the cells for higher efficiency of cell adherence. The high glucose media is replaced with live cell imaging media before starting the confocal bioimaging. This media allows the cells to survive outside of their optimal growth conditions for a longer time during the imaging sessions.

#### b. Transfection

Transfection is a widely used cell culture technique that is used for the introduction of foreign nucleic acids into a eukaryotic cell. The EPAC S^H187^ FRET biosensor and the PKA-R1α buffer protein are transfected in the HEK293 cell line using Lipofectamine 2000 in a 2:1 ratio. This reagent is composed of liposomes, which are essentially lipid complexes having a similar composition to that of cell membranes. These complexes interact with the plasmid DNA and facilitate its uptake and expression inside the cells. The cells are transfected 24 hours before the imaging sessions. 150 µL Opti-MEM along with 2 µL Lipofectamine 2000 is incubated along with 1 µg/µL plasmid for 15 minutes before dividing the mixture equally among the cells plated in a full 8-well IBIDI. After approximately 16-20 hours of incubation, the media is changed to live cell imaging media and FRET signals are measured using confocal microscope.

### CELL PREPARATION FOR MICROPLATE READER EXPERIMENT

#### a. Cell plating and transfection

The HEK293 cells are seeded in NUNC black 96-well microplates having a maximum capacity of 300 μL of media per well. The black opaque flat-bottom microplates facilitate minimum back-scattered light and background fluorescence. The cell suspension consists of 250,000 cells/mL. The seeding format for a concentration curve corresponds to 4 repetitions per iso dose in every column, ranging from 10 pM to 10 μM followed by Forskolin and IBMX. Negative control includes untransfected cells and the background intensity signal from wells consisting only of media is deducted during data analysis. All the wells are coated with 0.01% of PLL before cell seeding.

The cells are co-transfected with either EPAC S^H187^ or EPAC S^H188^ biosensor and PKA-R1α using Polyethylenimine (PEI) in a 3:1 ratio. After counting the cells using a haemocytometer, 250 μL of Opti-MEM is incubated with 15uL PEI and 5 μL DNA independently for 5 minutes and then for 15 minutes after mixing them together before adding them to the cell suspension. Each well consists of 50,000 cells in 200 μL of high glucose media. An 8-channel micropipette is used for seeding the cells from the suspension into the wells. The cells are imaged after 24 hours using the CLARIOstar Plus Microplate Reader.

### MICROSCOPY AND SPECTROSCOPY

#### a. Confocal laser scanning microscope

In our project, the Leica SP8 confocal laser scanning microscope is used to conduct ratiometric FRET measurements. Before starting the experiment, the temperature of the confocal microscope is brought up to 37°C to allow the cells to survive for a longer period. The cells are then visualised by repeatedly scanning a field of view in the *xyt* acquisition mode using the 63x oil immersion objective lens and making a time sequence using the LAS X software. We generate three (or four) imaging channels, namely donor, FRET, acceptor (and reporter) channels and perform sequential imaging for line scanning. The donor CFP excitation wavelength used is 405 nm and FRET is detected over a range of 520-570 nm. Similarly for the acceptor YFP, the excitation is provided using the 514 nm laser and the emission is observed over a range of 520-570 nm. The mCherry is excited at 561 nm (0.5%), and the emission is detected over 586-680 nm. The time interval for each frame is around 30 seconds, and the image pixel format is determined at 1024*1024 µm^2^. A complete time series takes approximately 25 minutes to image. Using the microscope control software LAS X, the scan speed of the time frame movies is set at 100 Hz, and for pixel size ∼100 nm (zoom factor 2.8), the pixel dwell time is determined at 1.2 μs.

#### b. Microplate reader

The microplate reader uses low noise photomultiplier tube detectors to conduct endpoint fluorescence intensity readout from the transfected HEK cells plated in the black 96 well plate. Before starting any measurement, it is crucial to ensure that the temperature stabilizes at 37°C. The cells are imaged using top optics that complies with the opaque flat bottom wells. The wells are scanned in a spiral shaking mode with a diameter parameter of 5 to help distribute the reagents uniformly and henceforth improving the overall consistency of the FRET assay. Donor fluorescence is measured using an excitation filter of 430 ± 20 nm and an emission filter of 480 ± 20 nm. FRET signals are acquired through a 520 ± 30 nm emission filter. For direct acceptor measurements, excitation is carried out at 497 ± 15 nm, and fluorescence emission is detected at 540 ± 20 nm. The mCherry-tagged buffering protein is excited at 558 ± 15 nm, and emission is collected at 605 ± 20 nm. The gain is kept constant at 1200 for all the selected multichromatics and the focal height is adjusted before every experimental run. An average duration of 15 minutes is required to obtain the fluorescent bidirectional readout from the donor signal, FRET, direct acceptor and reporter proteins.

### ANALYSIS

#### a. Bleedthrough correction

Crosstalk of two or more fluorophores having overlapping emission spectra or bleedthrough of this fluorescence emission is a fundamental issue that needs to be addressed for the investigation of quantitative FRET measurements. It is mostly seen in multichannel image analysis when fluorescence from one signalling channel seeps through to the neighbouring channel of interest. For our experiment, to improve this signal-to-noise ratio, we transfected the cells with only donor CFP tagged-mTurquoise-β2-AR plasmid and calculated the signal measured in the FRET channel, i.e., the bleedthrough. The corrected FRET values are calculated by eliminating the bleedthrough value of 0.54 in our experiments using the formula-

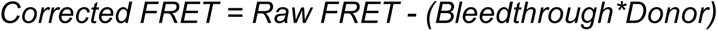

#### b. Curve fitting

To determine the EC50 of the Iso stimulation in the concentration curves of EPAC S^H187^ and PKA-R1α, we have used Hill equation in GraphPad prism, constraining the rate or the Hillslope to its standard value of 1. The equation is mentioned as follows.

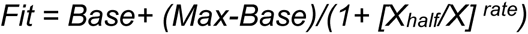

#### c. Automated single-cell segmentation and FRET extraction

Single-cell traces were extracted from the confocal time series using TrackMate 7 (Ershov et al. 2022) with the Cellpose detector (Stringer et al. 2020), which segments each cell *de novo* in every frame and thereby follows both cell displacement and shape change over the ∼25 min acquisition. Segmentation was performed on the direct acceptor channel, chosen because it provides a stable cell outline throughout the series, using the pre-trained *cyto* model with an expected object diameter of the range 15-30 µm. The resulting label masks were propagated into TrackMate and linked across frames with the simple LAP tracker (maximum linking distance varying between 1-5 µm, gap-closing distance 5 µm, maximum frame gap determined according to cell displacement in order to assign the same track id to a cell mask to bridge over a missed detection), yielding one continuous track per cell.

For each track and each frame, the mean intensity within the mask was read out from the donor, FRET and acceptor channels, and, in co-transfected samples, from the mCherry channel. Nuclear regions were segmented separately by the same procedure using the ‘nuclei’ pre-trained model for the comparison of nuclear and cytosolic kinetics.

Tracks were retained for analysis only if they spanned the complete time series including the terminal forskolin/IBMX step, remained fully within the field of view, showed no division event, and contained no saturated pixels in either FRET channel. Overexpressing cells were identified by mCherry signal above and the per-cell mean mCherry intensity was retained as a reporter of PKARIα expression level for the correlation analyses.

### Kinetic model of buffered cAMP

Cytosolic cAMP dynamics were described by a minimal deterministic model in which cAMP is produced by adenylyl cyclase (AC), degraded by phosphodiesterase (PDE), and reversibly bound by a single class of high-affinity sites representing PKARIα. Free cAMP, *c*, and buffer-bound cAMP, *b*, evolve as

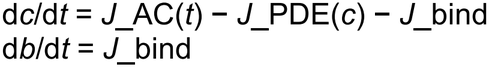

with the buffer treated as a single-site reversible ligand trap of total site concentration *B*_T,

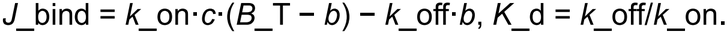

AC activity combines a constitutive term with an agonist-driven term incorporating receptor desensitisation following (Violin et al. 2008):

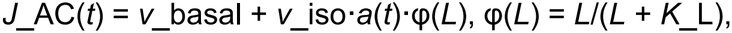

where φ(*L*) is fractional β-AR occupancy at isoproterenol concentration *L*(*t*) and *a*(*t*) is a receptor-availability variable,

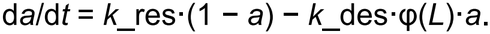

Degradation was modelled as [first-order / Michaelis–Menten] with a PKA-dependent gain,

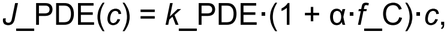

with *f*_C the free catalytic-subunit fraction, reflecting the enhancement of PDE4 activity by PKA-mediated phosphorylation (Mika and Conti 2016).

Two structural variants were implemented as toggles. In C-subunit-sequestration mode, excess regulatory subunit lowers the free catalytic fraction through a saturable function of *B*_T, *f*_C = *f*_C,0·*g*(*B*_T) with *g* monotonically decreasing and saturating; the resulting reduction in tonic PDE phosphorylation lowers the effective *k*_PDE and raises basal *c*. This reproduces the modest experimental elevation of resting cAMP under overexpression while leaving the buffering term itself set-point-neutral: since *J*_bind = 0 at steady state, a purely reversible buffer cannot displace the fixed point defined by *J*_AC = *J*_PDE, however large *B*_T or however low *K*_d.

Equations were integrated in IgorPro 9.05 using forward Euler with fixed timestep Δ*t* = 0.01s

Table of the parameters used in the kinetic model of buffered cAMP.

| **Symbol** | **Interface name** | **Value** | **Units** | **Role** |
|---|---|---|---|---|
| Δt | dt | 0.01 | s | Integration timestep |
| t_stim | t_stim | 1000 | s | Time of stimulus onset |
| t_end | t_end | 5000 | s | Total simulated time |
| — | Mode | Step (sustained) | — | Stimulus protocol |
| V_max,AC | Vmax_AC | 1.5 | nM s<sup>-1</sup> | Adenylyl cyclase rate under stimulation |
| v_basal | basal_AC | 0.05 | nM s<sup>-1</sup> | Constitutive adenylyl cyclase rate |
| V_max,PDE | Vmax_PDE | 2 | nM s<sup>-1</sup> | Maximal phosphodiesterase rate |
| K_m,PDE | Km_PDE | 200 | nM | Michaelis constant for cAMP hydrolysis |
| α | alpha_PDE | 1 | dimensionless | Gain of PKA-dependent enhancement of PDE activity |
| C_total | C_total | 100 | nM | Total catalytic subunit concentration |
| K_a,PKA | Ka_PKA | 100 | nM | cAMP concentration for half-maximal PKA activation (as holoenzyme) |
| — | C sequest. mode | C sequestration (Interp. 1) | — | Structural variant selected |
| R_total | R_total | 100 | nM | Endogenous PKARIα binding sites |
| R_extra | R_extra | 1000 | nM | Additional sites under overexpression (0 for control) |
| K_d,R | Kd_R | 10 | nM | Buffer dissociation constant |
| k_on | kon | 1 × 10<sup>-3</sup> | nM<sup>-1</sup> s<sup>-1</sup> | Association rate constant (= 10<sup>6</sup> M<sup>-1</sup> s<sup>-1</sup>) |
| k_off | koff_R | 0.01 | s<sup>-1</sup> | Dissociation rate constant |
| — | Buffer type | Reversible (normal buffer) | — | Buffer variant selected |
| — | Desensitisation mode | GRK/β-arrestin (HEK293) | — | Receptor module selected |
| k_des | k_des | 0.01 | s<sup>-1</sup> | Desensitisation rate |
| k_res | k_res | 0.002 | s<sup>-1</sup> | Resensitisation rate |
| a<sub>0</sub> | f_act0 | 0.2 | dimensionless | Initial fraction of active receptor |
| c<sub>0</sub> | cAMP0 | 10 | nM | Initial free cAMP |

---

**Supplementary Figure 1:**
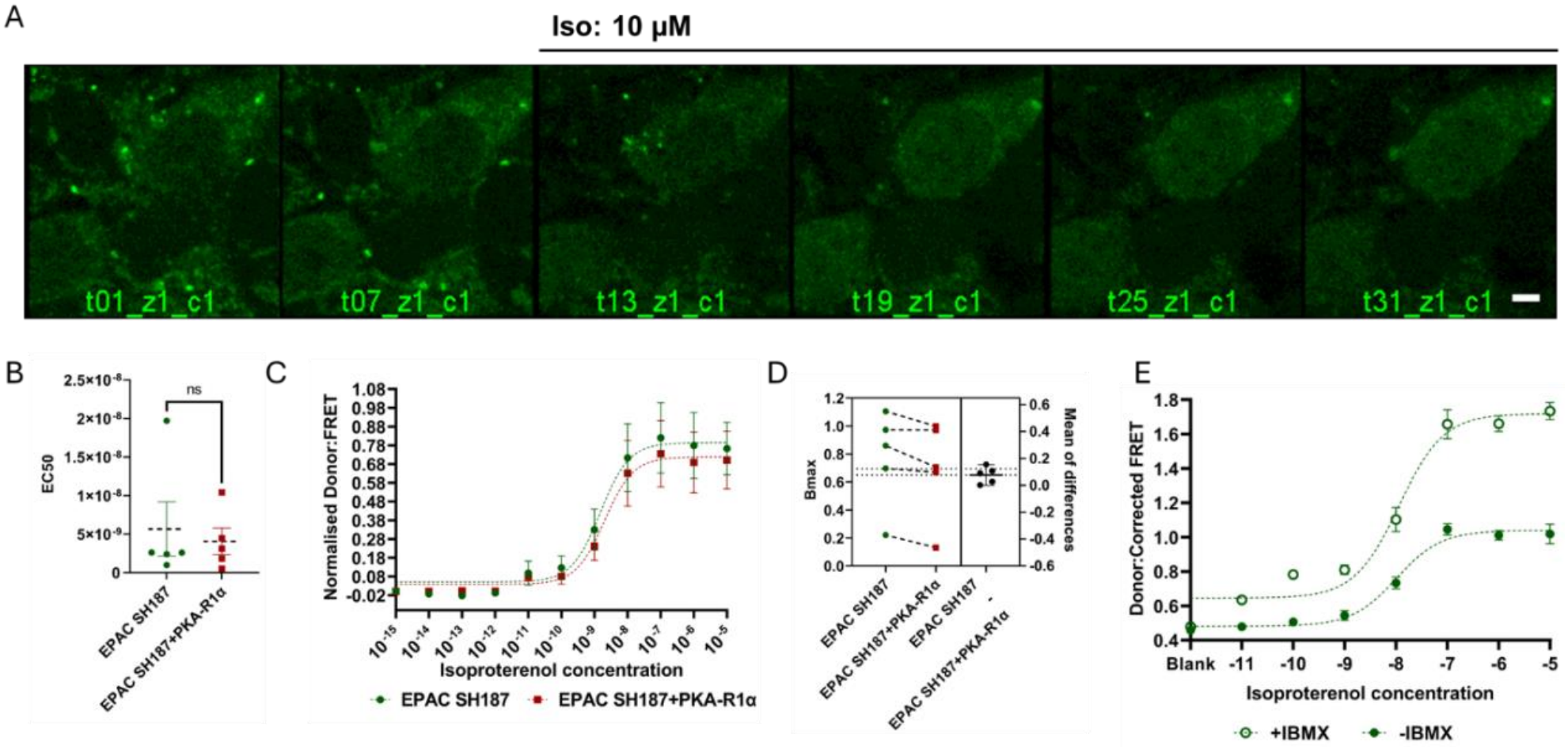
**A)** Quantification of PKARIα microscopic puncta in the cytosol of HEK293 cells identified using 10 µM fluorescent cAMP analogue, 8-F-cAMP upon stimulation by 10 µM isoproterenol. The decrease in fluorescence seen in frame 19 (4th image in the series) indicates that the fluorescent cAMP analogue, 8-FDA-cAMP is displaced by the endogenous cAMP produced because of agonist stimulation within the PKARIα micro-puncta. Scale bar is 10 μm. **B)** EC50 of control (green) and PKARIα overexpressing cells (red) from concentration-response curves after 10-15 minutes of isoproterenol stimulation as shown in figure 1C. **C)** Consecutive readout of EPAC S^H187^ and EPAC S^H187^+PKARIα concentration curve displaying normalised donor:FRET response measured using microplate reader in response to Isoproterenol stimulation after 20-25 minutes. Error bars represent s.e.m., calculated for N= 5 experiments having 50,000 cells/well, an average of 4 wells for every dose of Isoproterenol per experiment. **D)** Corresponding Bmax for paired EPAC S^H187^ and EPAC S^H187^+PKARIα concentration curves after 20-25 minutes of stimulation as seen in panel **C** and the mean difference is estimated here. Average Bmax for EPAC S^H187^ is 0.79 ± 0.2 and that of EPAC S^H187^+PKARIα is 0.7 ± 0.2. Paired t-test assessed p value of 0.05. Using the non-linear fit, the EC50 for EPAC S^H187^ and EPAC S^H187^+PKARIα is 1.5 nM and 2 nM, respectively. **E)** Effect of increase in endogenous cAMP level is seen in the concentration-response curve of free cAMP obtained from endpoint FRET analysis measured using microplate reader in response to isoproterenol stimulation with and without IBMX treatment after 10-15 minutes. Error bars represent s.e.m from an average of 4 wells having 50,000 cells/well for every dose of Isoproterenol. Using the non-linear fit, the EC50 for +IBMX and -IBMX is 11.4 nM and 10.2 nM, respectively.

**Supplementary Figure 2.**
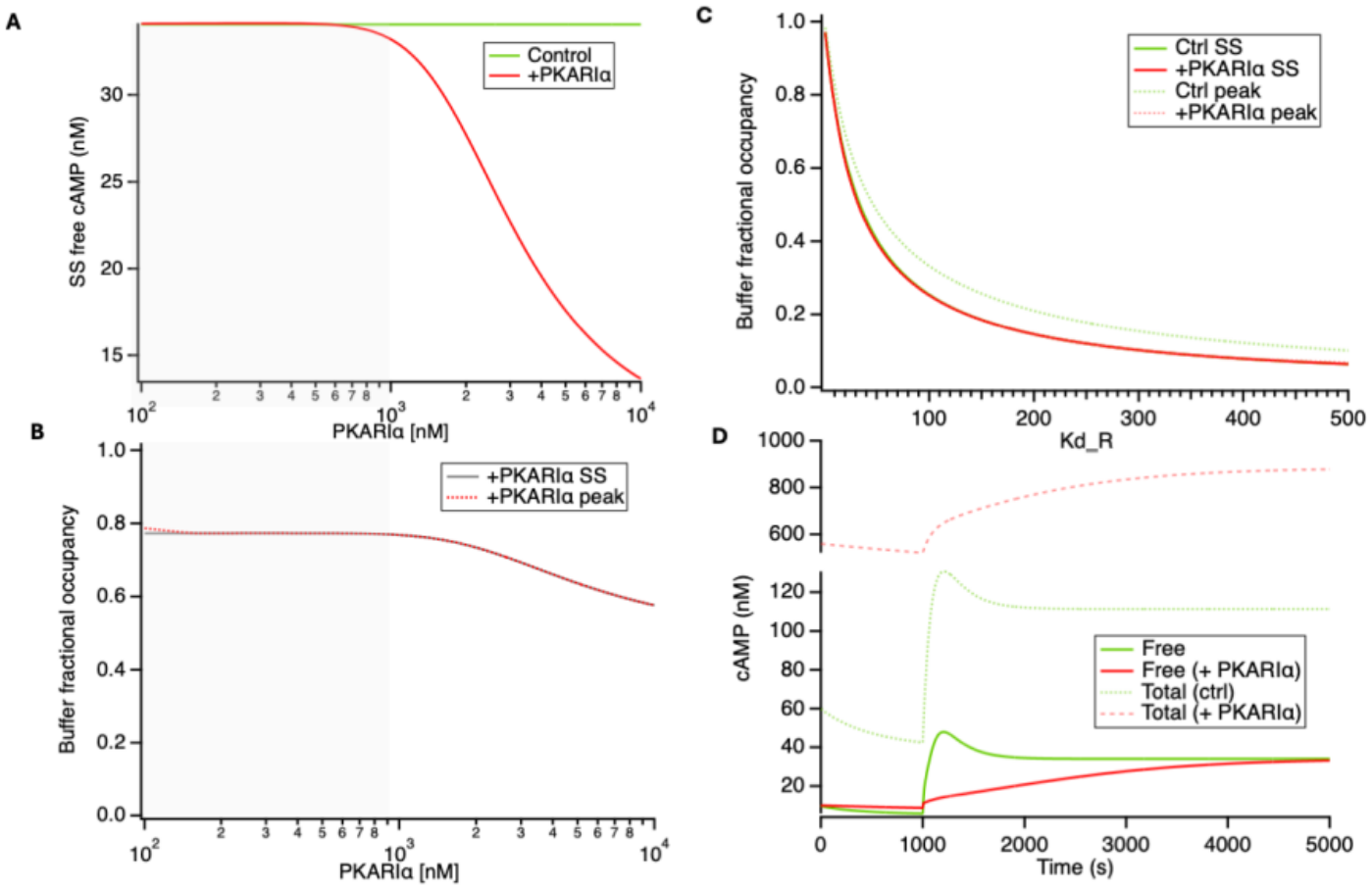
**A)** Steady-state free cAMP as a function of PKARIα expression level. Free cAMP at steady state is fixed by the balance of synthesis and degradation and is invariant to the amount of buffer added within 10x overexpression. The two conditions superimpose at ∼33 nM within expression levels ranging from endogenous (set at 100 nM) up to 1µM. **B)** Buffer fractional occupancy as a function of PKARIα expression level, at steady state (solid) and at the peak of the transient response (dotted). Resting occupancy is set by Kd and the concentration of steady-state free cAMP, and it is largely independent of the expression level. **C)** Buffer fractional occupancy as a function of the regulatory-subunit dissociation constant (Kd_R (nM)), at steady state (solid) and peak (dotted) for both conditions. Occupancy falls from near-saturation at low Kd to negligible at high Kd. At low Kd the buffer is essentially saturated at rest and retains no headroom to absorb a further transient; buffering therefore requires Kd sufficiently above resting free cAMP. **D)** Simulated time course of free (solid) and total (dotted) cAMP for a sustained stimulus applied at t ∼ 1000 s. Overexpression (10x) attenuates and delays the free-cAMP transient peak (red vs. green) while both traces relax to the same steady-state level; total cAMP is markedly elevated under overexpression, reflecting the large bound reservoir. Kd is set at 10 nM in this simulation.

**Supplementary Figure 3:**
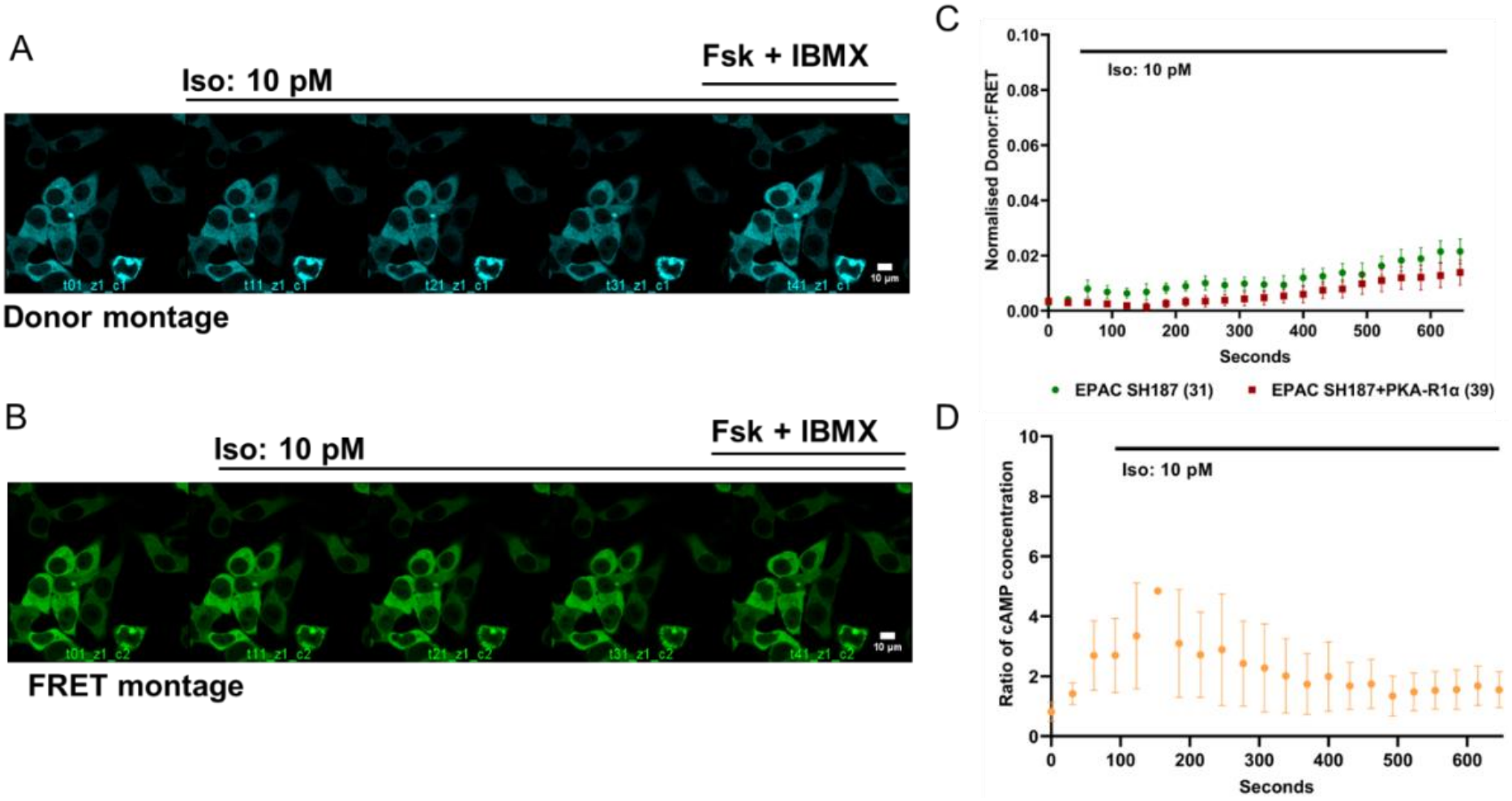
Montage of confocal images of cells transfected with EPAC S^H187^ FRET cAMP biosensor as seen in the donor (**A**) and FRET (**B**) channels observed due to 10 pM isoproterenol stimulation at frame 11 and Forskolin + IBMX at frame 41. **C)** Confocal FRET measurements of subcellular cAMP kinetics in PKARIα overexpressed cells (red plot) in comparison with cells expressing only EPAC S^H187^ FRET biosensor (green plot). PKARIα buffers cAMP surge after addition of 10 pM Isoproterenol and hence lowers free cAMP level as compared to control cells expressing only the biosensor. Error bars represent s.e.m. for n= 31 (EPAC S^H187^) and 39 (EPAC S^H187^+PKARIα) cells from N= 4 independent biological replicates. **D)** Corresponding ratio of average cAMP response between HEK293 cells expressing only the biosensor and those co-expressing PKARIα as seen in panel **C**.

**Supplementary Figure 4:**
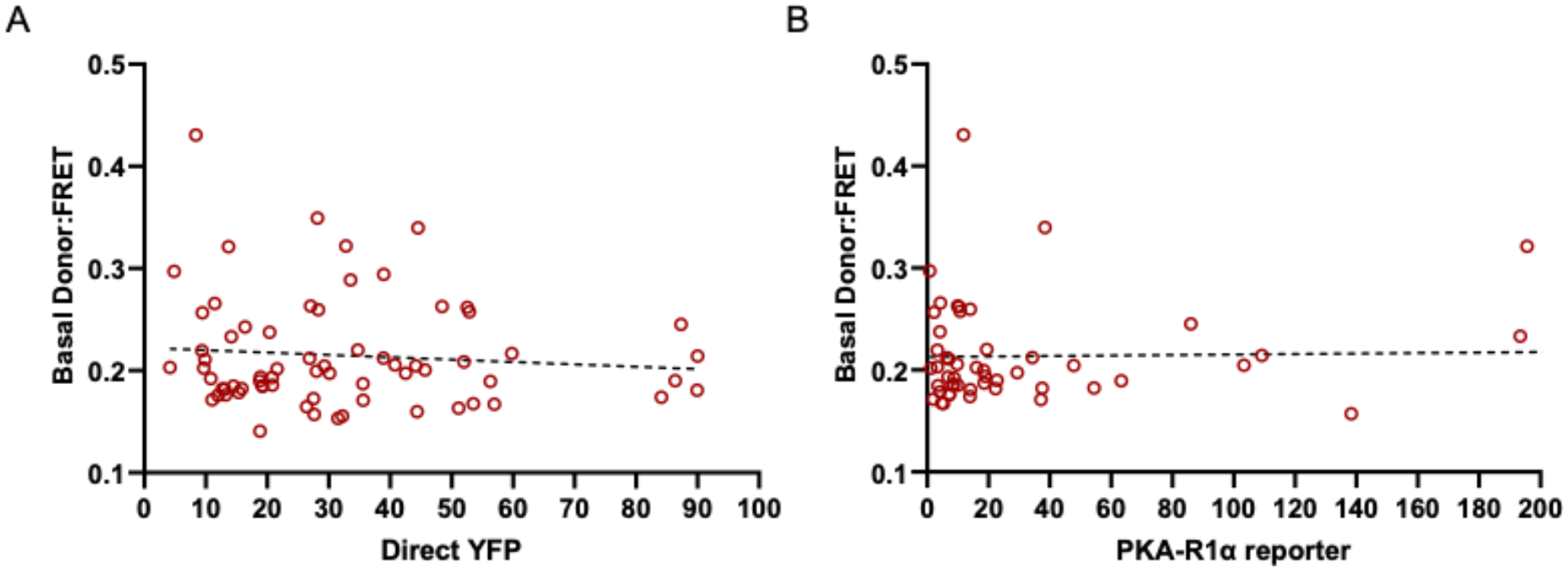
Dependence of constitutive cAMP level upon sensor and buffer expression levels. **A)** Correlation between initial constitutive cAMP level and fluorescence signal of direct acceptor as a representation of biosensor expression. Simple linear regression fit for the slope assessed p value of 0.45. **B)** Correlation between initial constitutive cAMP level and fluorescence signal of mCherry as a representation of PKARIα reporter. Simple linear regression fit for the slope assessed p value of 0.7. n= 68 in **A**) and n= 50 cells in **B**) co-expressing PKARIα and biosensor from N= 4 independent experiments.

**Supplementary Figure 5:**
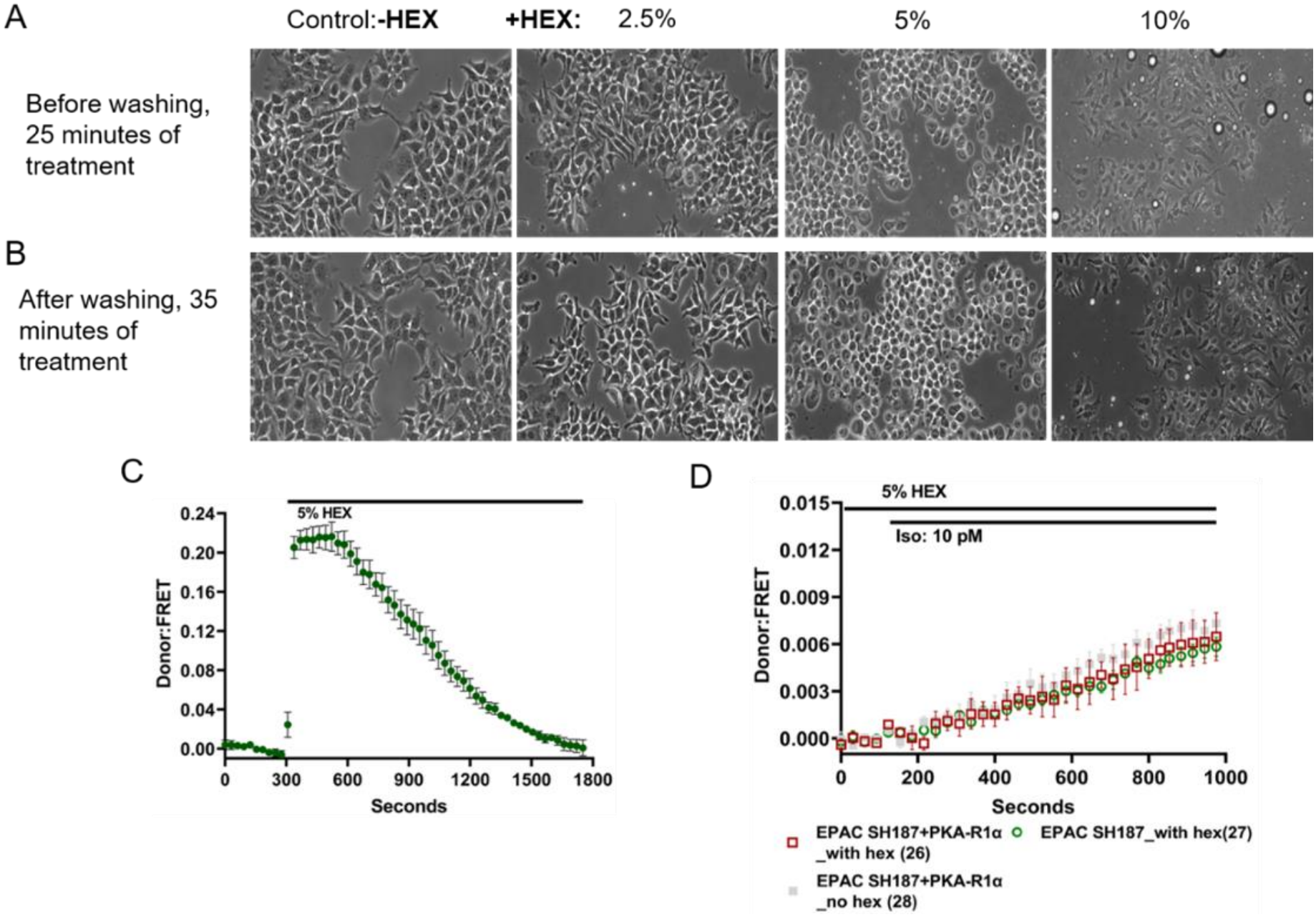
Effect of disrupting PKARIα phase condensates using 1,6-Hexanediol. HEK293 cell viability before and after treatment with increasing concentrations of 1,6-Hexanediol. Brightfield microscopy images are acquired before (**A**) and after (**B**) washing the treated cells with 1X PBS twice. **C)** Effect of treating HEK293 cells expressing EPAC S^H187^ with 1,6-Hexanediol on the FRET readouts. A transient increase in donor:FRET ratio returns to pre-stimulation steady state levels after approximately 30 minutes in n= 4 cells from one experiment. Error bars represent s.e.m. **D)** Confocal single cell FRET measurements of cAMP kinetics as an effect of 5% 1,6-hexanediol pre-treatment (hollow green circles for control cells and hollow red squares for PKARI*α* overexpressing cells) as opposed to non-treated cells (solid green circles and red squares respectively) with 10 pM isoproterenol. Error bars represent s.e.m. for n= 26 (EPAC S^H187^+PKARIα_with hex), 28 (EPAC S^H187^+PKARIα_no hex) and 27 (EPAC S^H187^_with hex) cells from N= 3, 3 and 2 independent biological replicates respectively.

